# Atom-level attribution of protein mutation scores for folding and binding

**DOI:** 10.64898/2026.12.09.772578

**Authors:** Shantong Hu, Zhenya Chen, Yi-Xin Huo

## Abstract

Predicting how amino acid substitutions change folding or binding free energy helps identify protein variants with greater stability or higher affinity. A central challenge is learning how substitutions alter local atomic interactions. We developed NecTo to address this challenge by recovering masked amino acid identities from protein structures. For each candidate amino acid, the model learns a site self-energy and a contribution from each visible heavy atom within 10 Å. On a fixed wild-type structure, local and cross-partner score differences rank folding and binding effects, respectively. Across common cohorts evaluated by 15 methods per task, NecTo achieved the highest weighted Spearman correlation for folding (0.667) and the highest binding point estimate (0.431). Matched controls supported chemical selectivity in side-chain–backbone hydrogen bonds and T-shaped aromatic contacts. A local web interface ranks mutations and maps each atom’s contribution to the mutation score onto the reference structure to guide experimental variant selection.

## Introduction

Protein folding and protein–protein binding depend in part on networks of non-covalent interactions, including hydrogen bonds, salt bridges, hydrophobic packing and aromatic contacts^1–4^. A substitution can perturb these networks and alter the free-energy difference between folded and unfolded states or between bound and unbound states.

For example, a tyrosine hydroxyl group can donate a hydrogen bond to a nearby backbone carbonyl oxygen. Substituting phenylalanine leaves the aromatic ring in place and removes the hydroxyl group. Losing an internal hydrogen bond can alter folding stability^5^. Losing a hydrogen bond across an interface can alter affinity^6^. Both cases raise the same question: which contacts between the mutated site and its surroundings does the substitution affect?

A structure records amino acid identities and atomic positions but does not specify how strongly a neighbouring atom favours a candidate. Early fixed-backbone design enumerated side chains that packed into a protein core without steric overlap^7^. Inverse folding models such as ProteinMPNN predict amino acid probabilities from protein backbones^8^. FAMPNN conditions sequence design on neighbouring side chains and models their conformations^9^. PottsMPNN ranks mutation effects using single-residue and residue-pair score terms^10^. Inverse folding models can also be aligned with measured binding effects^11^. Even when an inverse folding model favours tyrosine over phenylalanine, the difference between candidate probabilities does not specify the nearby carbonyl oxygen’s contribution. Exposing that contribution requires an explicit atom-level term in the candidate score.

NecTo learns these atom-level terms directly by recovering masked native identities from protein structures. Drawing on score decompositions from fixed-backbone design^12,13^, NecTo assigns each candidate a site self-energy and a contribution from each visible heavy atom within 10 Å. A coupling term accounts for each pair of mutually neighbouring masked sites. The sum defines the conditional probabilities, so the native-identity loss trains the terms assigned to individual atoms. Differences between wild-type and mutant scores ranked folding and binding effects across benchmarks and exposed specific atomic contributions to the predicted effects. For each candidate, the site term uses the residue’s chemical structure and its local backbone geometry, packing and solvent exposure. The atom terms use the same masked environment for every candidate, so they show how a specified environmental atom changes the preference between candidates.

## Results

### NecTo decomposes single-site amino acid scores into self-energy and atom-level interactions

NecTo uses the native amino acid identity to train two components of the candidate score: a self-energy for the amino acid at its site and a contribution from each visible environmental atom. At Tyr101 in chain B of 1VFB^14^, the model masks the native amino acid identity and side chain, leaving the same environment for all 20 candidates (Fig. 1a). SelfNet calculates the candidate self-energy. InterNet scores each of the 208 visible heavy atoms within 10 Å of the site’s virtual Cβ. The side-chain oxygen OD1 of Asp119 in chain C occupies one row in the resulting matrix, with one score for each candidate (Fig. 1b). For tyrosine, the atomic terms sum to −4.306 and the self-energy is +1.435. The total, −2.871, is the lowest of the 20 scores and gives tyrosine the highest conditional probability (Fig. 1c).

**Fig. 1.**
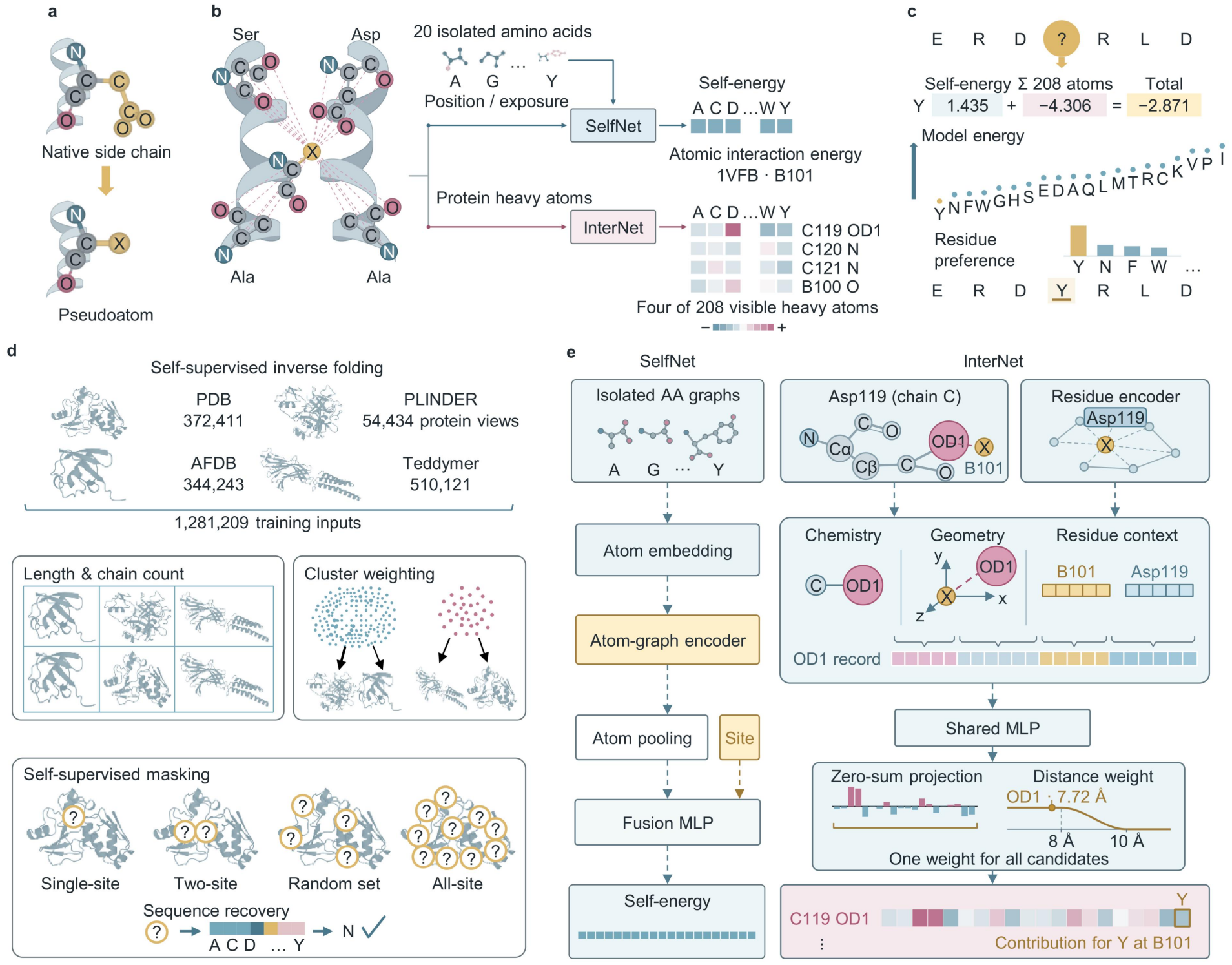
Atom-level scoring and self-supervised inverse-folding training in NecTo. **a** X marks the target site after masking its side chain. **b** SelfNet computes candidate self-energies and InterNet scores environmental heavy atoms. The matrix shows five of 20 candidates (columns) and four of 208 visible heavy atoms (rows). Blue denotes negative contributions and pink denotes positive contributions. **c** Candidates at residue 101 of chain B in 1VFB are ranked by increasing total score E, the sum of the self-energy and all atom terms. Bar heights give candidate probabilities from softmax(−E). Scores and their components are dimensionless model values. **d** Training inputs were grouped by structure length and chain count and sampled with sequence-cluster weighting. Single sites, pairs of spatial neighbours, random sets of sites and all sites were each masked in 25% of training updates. **e** SelfNet combines the candidate amino acid’s atom graph with site features. The OD1 atom of Asp119 in chain C illustrates how InterNet uses an atom’s chemistry, local geometry and residue context to score its contribution to each candidate.

We trained NecTo on 1,281,209 structural inputs from the Protein Data Bank (PDB), PLINDER, the AlphaFold Protein Structure Database (AFDB) and Teddymer^8,15–19^. These include individual chains, multichain complexes and pairs of contacting domains. We used four masking strategies (Fig. 1d). The training loss was the negative log conditional probability of the native identity. Both networks were trained jointly, with pairwise couplings included for mutually neighbouring masked sites. The loss reached the atom-scoring parameters through the sum used to calculate each candidate’s probability. The four regimes mask single sites, spatially neighbouring pairs, random sets of sites or all valid sites. Each accounts for one-quarter of the training updates.

SelfNet uses the candidate’s chemical graph and the site’s backbone conformation, packing and solvent exposure. InterNet uses information about the target and neighbouring residues, together with the environmental atom’s element, position within its residue and local geometry. A backbone oxygen and a side-chain oxygen in the same neighbour can therefore contribute differently to the same candidate score (Fig. 1e).

### NecTo uses local interactions to predict the effects of mutations on folding and binding

We compared wild-type and mutant scores on the same wild-type structure. The folding score includes interactions with environmental atoms and couplings between mutated sites. The binding score retains cross-partner terms (Fig. 2a). NecTo had the highest point estimate on both common cohorts, which comprised 366,334 folding and 5,089 binding observations scored by all 15 methods for each task (Fig. 2b). Its weighted Spearman rank correlation coefficient (SPCC) for folding was 0.667, compared with 0.648 for PottsMPNN^10^ and 0.596 for FoldX^20,21^ (Fig. 2c). The paired difference relative to PottsMPNN was +0.019 (95% CI [0.007, 0.032]). MegaScale contributed 98.2% of the folding observations. With equal weight per protein, NecTo also ranked above PottsMPNN (0.541 versus 0.499, Supplementary Fig. 1b). For binding, NecTo reached 0.431 and FoldX 0.387 (Fig. 2d). The paired difference relative to FoldX was +0.043, with a 95% CI spanning zero [−0.041, 0.133]. NecTo ranked above FoldX on the SKEMPI 2.0 benchmark^22^ and below it on AB-Bind^23^. The difference was largest for single substitutions (0.438 versus 0.348) and small for variants with two or more substitutions (Supplementary Fig. 1c,d). As a force-field control, we repacked and locally relaxed side chains on a fixed backbone using TMol^24,25^. Folding scores used the folded-state energy difference, and binding scores used the complex energy minus the energies of the separated partners (Supplementary Method 6). On the same cohorts and with the same weights, TMol reached 0.583 for folding and 0.294 for binding (Fig. 2c,d).

**Fig. 2.**
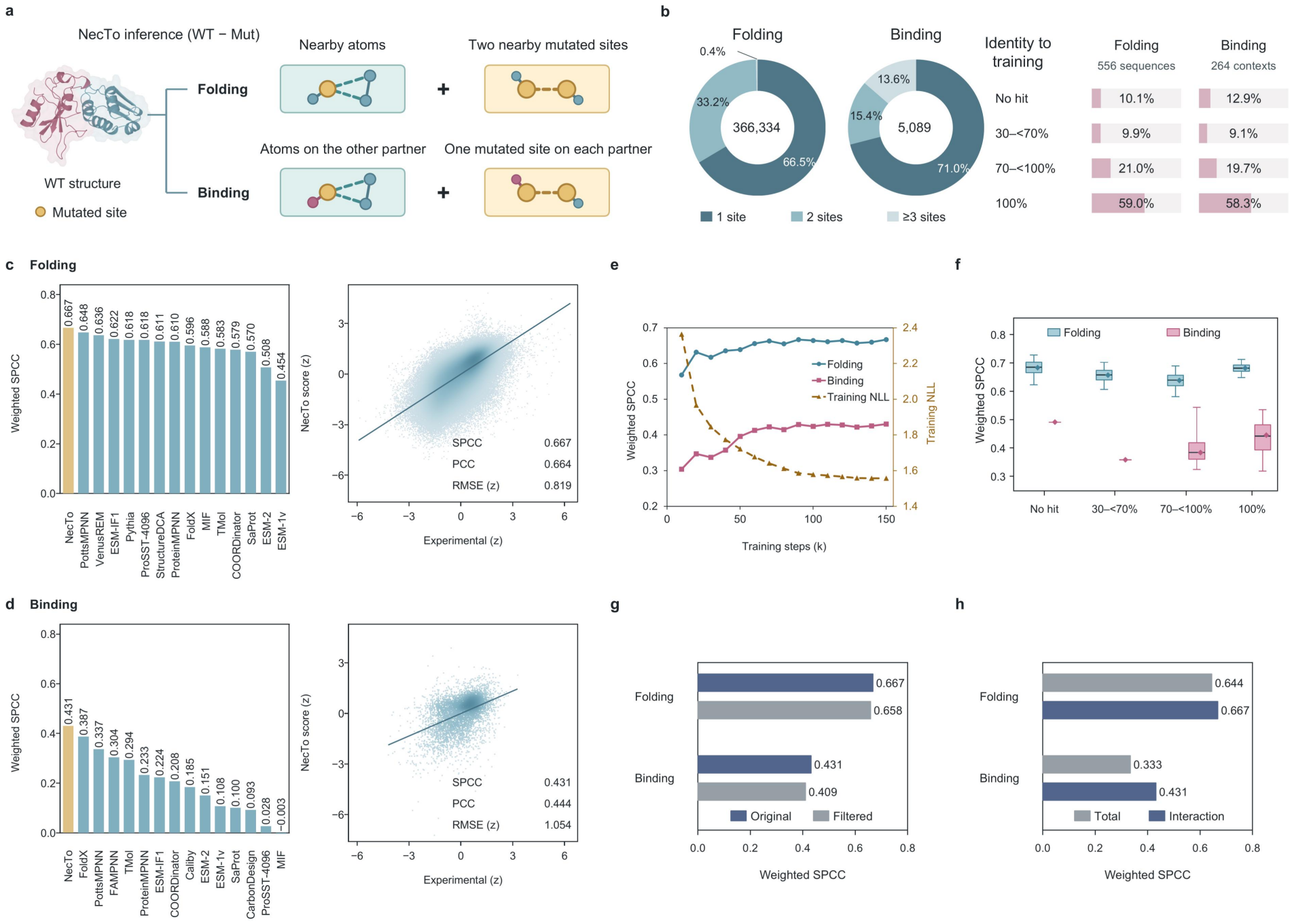
Scoring and benchmarking mutation effects on folding and binding. **a** Folding scores local atom interactions and couplings between neighbouring mutated sites. Binding retains only cross-partner terms. Both scores use wild type minus mutant (Supplementary Table 1). **b** Ring centres show shared cohort sizes. Sectors group observations by substitution count. The 15-method cohorts covered 366,334 of 367,659 quantitative folding ΔΔG records and 5,089 of 5,291 binding ΔΔG records. Another 17 folding records reported only absolute ΔG. Each background required at least three shared observations and variation in measurements and in each method’s finite predictions. Bars group the 556 folding reference sequences and 264 binding structural contexts in the full benchmarks by sequence identity as in f. **c** Folding, 366,334 shared observations. NecTo minus PottsMPNN was +0.019 (95% CI [0.007, 0.032]). Bars show observation-weighted within-background SPCC. Measurements (x) and NecTo scores (y) were standardized within backgrounds. Darker colours show higher density. The line is a linear fit. PCC, Pearson correlation coefficient. RMSE, root mean square error in standardized units. **d** Binding, 5,089 shared observations. NecTo minus FoldX was +0.043 (95% CI [−0.041, 0.133]). Axes, weights and statistics are as in c. Inverse-folding baselines used method-specific protocols. PottsMPNN used the mutation score for the complex minus the sum for the separated partners (bound − unbound). **e** The left axis gives weighted SPCC on each task’s common cohort. The dashed line on the right gives inverse-folding training negative log-likelihood (NLL), averaged over the 10,000 steps ending at each point. **f** Groups use sequence identity to the training set over the aligned region. Hits require ≥30% identity, ≥90% query coverage and E ≤10⁻³. Folding uses the best hit. Binding uses the lowest identity among chain-wise best hits, with any unmatched chain placing the complex in the no-hit group. Diamonds show weighted SPCC in each bin. Related proteins or complexes were resampled as blocks (5,000 replicates for folding and 10,000 for binding). Boxes span the interquartile range, centre lines mark medians and whiskers span the 2.5th to 97.5th percentiles of the resampled estimates. The first two binding bins contained only six and five blocks, respectively, below the ten required for a box, so only point estimates are shown. **g** Weighted SPCC on matched cohorts after 150,000 steps of training on the original dataset (indigo) or a dataset filtered by sequence similarity and parent-structure relationships (grey). **h** The total score (grey) is the WT − Mut difference for all three terms (self-energy, atom interactions and site couplings) on the folded wild-type structure or intact complex. The interaction score (indigo) uses the terms in a on the same structure.

From 10,000 to 150,000 training steps, weighted SPCC increased from 0.568 to 0.667 for folding and from 0.304 to 0.431 for binding (Fig. 2e). For folding, backgrounds with no qualifying hit and those with 100% identity to a training sequence had similar correlations (0.683 and 0.681). For binding, performance increased with sequence identity across the three groups with a hit (Fig. 2f). Filtering by sequence similarity and parent-structure relationships reduced the training set by 27.3%. With the same training settings, the filtered model reached 0.658 for folding and 0.409 for binding (Fig. 2g). Filtering changes both the similarity and the size of the training set, so this comparison does not isolate either effect.

With model weights, structures and observations held fixed, replacing the total score with the interaction score increased weighted SPCC from 0.644 to 0.667 for folding and from 0.333 to 0.431 for binding (Fig. 2h). For folding, adding back the folded-state site self-energy gave 0.644, and correcting it against a fully exposed reference gave 0.648 (Supplementary Fig. 1a). For binding, adding the site self-energy difference between the complex and separated partners to the cross-partner score gave 0.403 (Supplementary Table 1). The interaction-only scores gave the highest correlations in both comparisons. The two binding comparisons use different baselines. The total score in Fig. 2h includes terms throughout the intact complex. The add-back test holds the cross-partner interaction score fixed and changes only the site self-energy term.

### Site self-energies vary with solvent exposure, and atomic scores reflect the chemical selectivity of contacts

To test whether self-energies reflect preferences for buried or exposed residues, we matched sites with similar backbone conformations within chains. In a ligand-bound structure of human YTHDC1^26^, replacing Ala with Trp raised the site self-energy by 5.017 model units at buried Ala390 and 0.536 at surface Ala436 (Fig. 3a). Across candidate pairs, the mean absolute self-energy difference was greater for buried sites in all 756 matched structures (Supplementary Fig. 2a). After centring by the mean candidate score at each site, Ala, Gly and Val scored lower at buried sites, whereas Trp, Phe and Tyr had smaller penalties at the surface. Ile was favoured over Leu at buried sites, and Leu over Ile at surface sites (Fig. 3b). This reversal between residues of similar size suggests that volume alone cannot explain the preference.

**Fig. 3.**
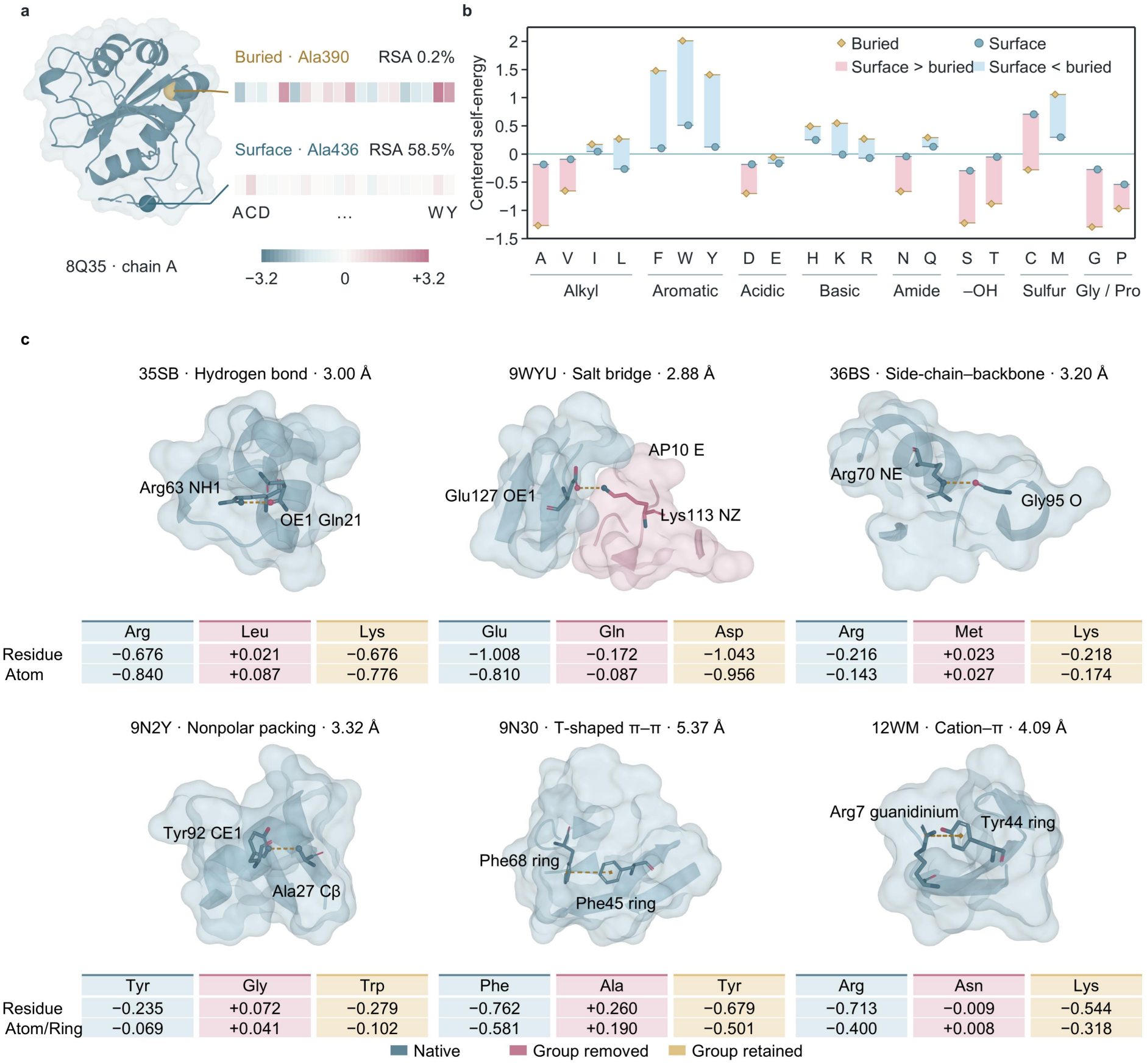
Site self-energies at buried and surface sites and atom contributions at six contact types. **a** Ala390 and Ala436 in chain A of human YTHDC1 (PDB 8Q35). Both rows use the same order of 20 candidates and the same colour scale. Blue and pink denote self-energies below and above the site mean, respectively. **b** Buried (RSA ≤ 5%) and surface (RSA ≥ 25%) sites were matched within chains and backbone φ and ψ angle bins. Diamonds and circles show mean centred self-energies for buried and surface sites, with equal weight per structure. Pink and blue bands indicate higher and lower surface values, respectively. **c** From left to right, the top row shows a side-chain–side-chain hydrogen bond, a salt bridge and a side-chain–backbone hydrogen bond. The bottom row shows nonpolar packing, a T-shaped π–π contact and a cation–π contact. Structures and distances are from the wild type. Blue, pink and gold columns show the native, group-removing and group-retaining candidates. Residue sums all scored heavy atoms of the partner residue, Atom denotes the labelled atom and Ring sums the six ring carbons. Lower scores are more favourable. See Supplementary Figs. 3 and 4 for matched controls and comparisons with partner-residue totals, respectively.

To test chemical selectivity, we assembled a separate panel of 198 structures and registered contact endpoints, candidate substitutions and matched controls before scoring (Supplementary Method 4). We held each candidate substitution fixed when comparing contacts and controls. Six illustrative wild-type contacts show scores for the native residue and candidates that retained or removed the relevant chemical group (Fig. 3c). The Gln21 side-chain oxygen and the Gly95 backbone oxygen both favoured Lys, which retained the hydrogen-bond donor, over candidates that removed it (Leu and Met, respectively). In the Glu127–Lys113 salt bridge, the partner Lys favoured Asp over Gln by 0.871 model units, with 0.869 attributable to its terminal nitrogen. The Cβ of Ala27 favoured Trp over Gly in a nonpolar contact. The Phe45 ring in a T-shaped contact favoured Tyr over Ala, whereas the Tyr44 ring in a cation–π contact favoured Lys over Asn. In matched controls within the same protein, side-chain–backbone hydrogen bonds showed a stronger preference for donor retention, and contacting T-shaped rings more often produced larger score changes than control rings at the same site (Supplementary Fig. 3b,c).

### Score contributions increase most during training for salt-bridge contact atoms and aromatic rings in T-shaped π–π contacts

We screened 198 structures and tracked the same 12,906 directed contacts from 197 structures and 195 sequence clusters at 10,000-step intervals through step 150,000. We measured the magnitude of the contact atom’s or ring’s contribution to the native amino acid score and its share of the partner residue’s absolute atomic contributions (Fig. 4). The largest magnitude gains were for salt bridges and T-shaped π–π contacts. Salt-bridge contact atoms increased from 0.070 to 0.460 model units, and their share rose from 15.7% to 46.8% at step 30,000 and 48.7% at step 150,000 (Fig. 4b). In four matched pairs of intrachain contacts involving a target Lys, partner Lys terminal nitrogens and partner Asp or Glu carboxylate oxygens had mean signed scores of +0.201 and −0.402, respectively (Supplementary Table 2). The aromatic ring’s share in T-shaped contacts rose from 62.3% to 70.7% by step 30,000, then stayed at 70–71%. Its contribution magnitude increased from 0.102 to 0.264 by step 30,000 and to 0.448 by step 150,000 (Fig. 4e).

**Fig. 4.**
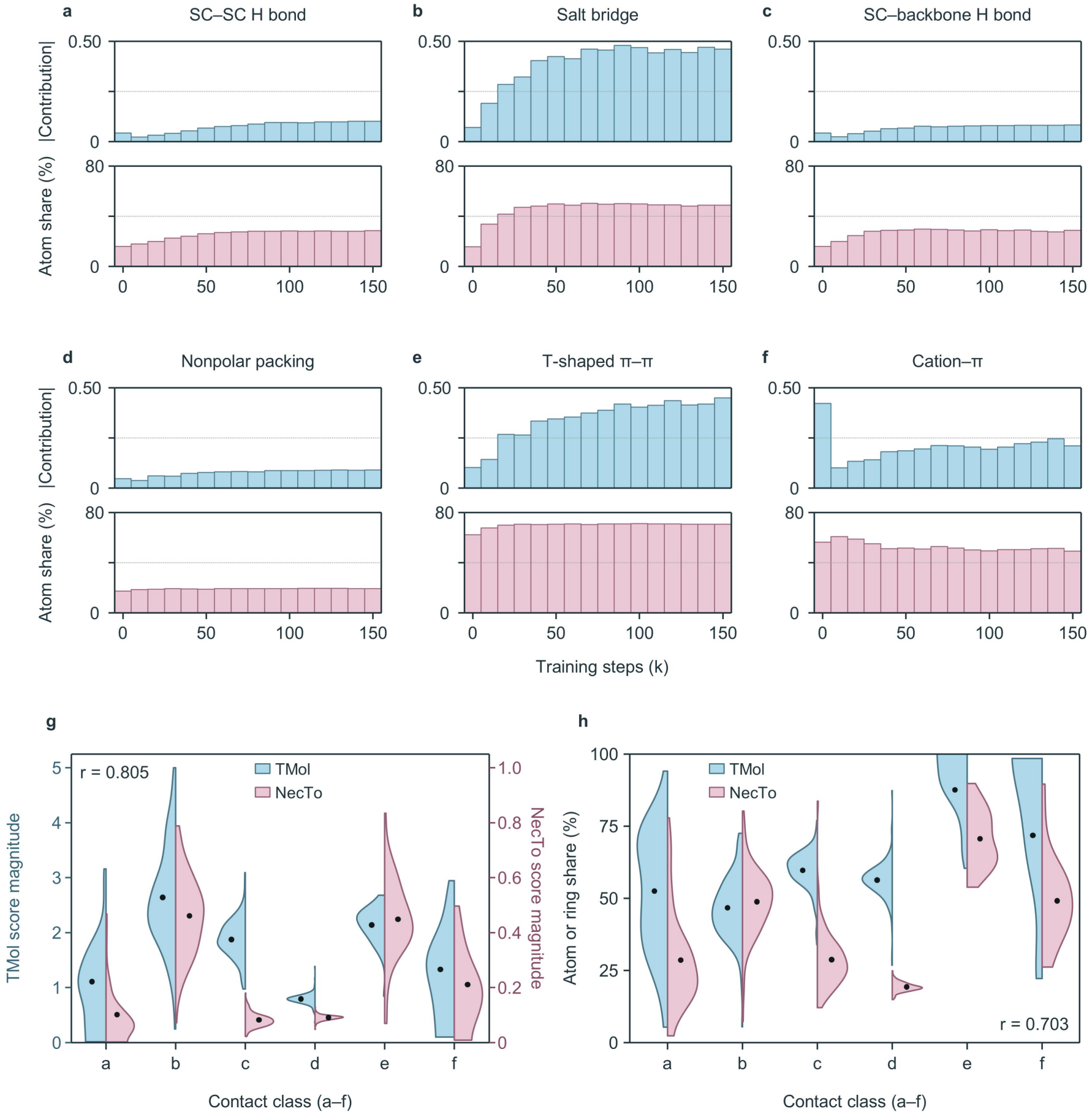
Contact-atom contributions during inverse folding training and comparison with TMol. **a** Side-chain–side-chain hydrogen bonds (201). **b** Salt bridges (521). **c** Side-chain–backbone hydrogen bonds (2,805). **d** Nonpolar packing (9,223). **e** T-shaped π–π contacts (126). **f** Cation–π contacts (30). Parentheses give directed contact counts. Blue shows the absolute contribution of the specified atom or the absolute value of the signed sum over six ring carbons. Pink gives the sum of their absolute contributions as a percentage of the corresponding sum over all visible partner heavy atoms. Training steps are in thousands. SC, side chain. **g** Raw cluster-mean contribution magnitudes. Read the blue left halves on the left axis (TMol native score units) and the pink right halves on the right axis (NecTo native amino acid score units). **h** Cluster-mean shares on a common percentage axis, with the same left–right order as in g. Contacts were averaged within structures, then structures within clusters. Classes a–f include 85, 136, 190, 192, 60 and 25 clusters. Black dots are equally weighted means across clusters. Pearson r compares the six pairs of class means in each panel.

The contacting atom’s share increased from 16.0% to 28.5% in side-chain–side-chain hydrogen bonds and from 15.8% to 28.7% in side-chain–backbone hydrogen bonds. The share for side-chain–backbone contacts had already reached 28.0% by step 30,000. Their final magnitudes were 0.101 and 0.082, respectively (Fig. 4a,c). For nonpolar packing, the contacting carbon’s magnitude increased from 0.046 to 0.091, while its share changed from 17.2% to 19.2% (Fig. 4d). In cation–π contacts, the ring’s final magnitude and share fell below their initial values (0.210 versus 0.421 and 49.0% versus 56.1%, respectively; Fig. 4f).

We compared NecTo at step 150,000 with the TMol beta2016 score on the same 12,906 directed contacts. The TMol comparison preserved the observed wild-type heavy-atom geometry and used the reconstructed structure described in Methods. TMol contributions combined nine weighted non-bonded terms between the target side chain and partner atoms. Each model’s magnitude used its native score units. Shares used the same visible partner heavy atoms, with all six ring carbons included for T-shaped π–π contacts. After averaging within structures and then within sequence clusters, both methods gave the largest mean magnitudes to salt bridges, followed by T-shaped π–π contacts. Across the six class means, Pearson’s r was 0.805 for magnitudes and 0.703 for shares (Fig. 4g,h). Salt-bridge contact atoms accounted for 48.7% of the contribution in NecTo and 46.7% in TMol. For T-shaped rings, these shares were 70.5% and 87.5%, respectively. The score magnitudes use different units. The comparison of their class means evaluates the ordering and relative variation across contact classes.

### A mutation analysis web interface shows which atoms influence folding and binding scores

Mutation Studio is a local web interface for ranking substitutions and displaying individual atom scores on the reference structure. For S146R in the p21μ peptide, a synthetic fragment comprising p21 residues 141–155, bound to proliferating cell nuclear antigen (PCNA)^27,28^, the scores of 74 PCNA heavy atoms sum to +0.9228. The carbonyl oxygen of His44 scores −0.0077 for serine and −0.0851 for arginine, contributing +0.0774 to the difference (Fig. 5a). This oxygen contacts Ser146 in one crystallographic copy of the reference complex^27^. Users load a reference structure, choose a folding or binding score and select a site and candidate. Selecting an atom in the three-dimensional view displays its scores for both candidates and their difference.

**Fig. 5.**
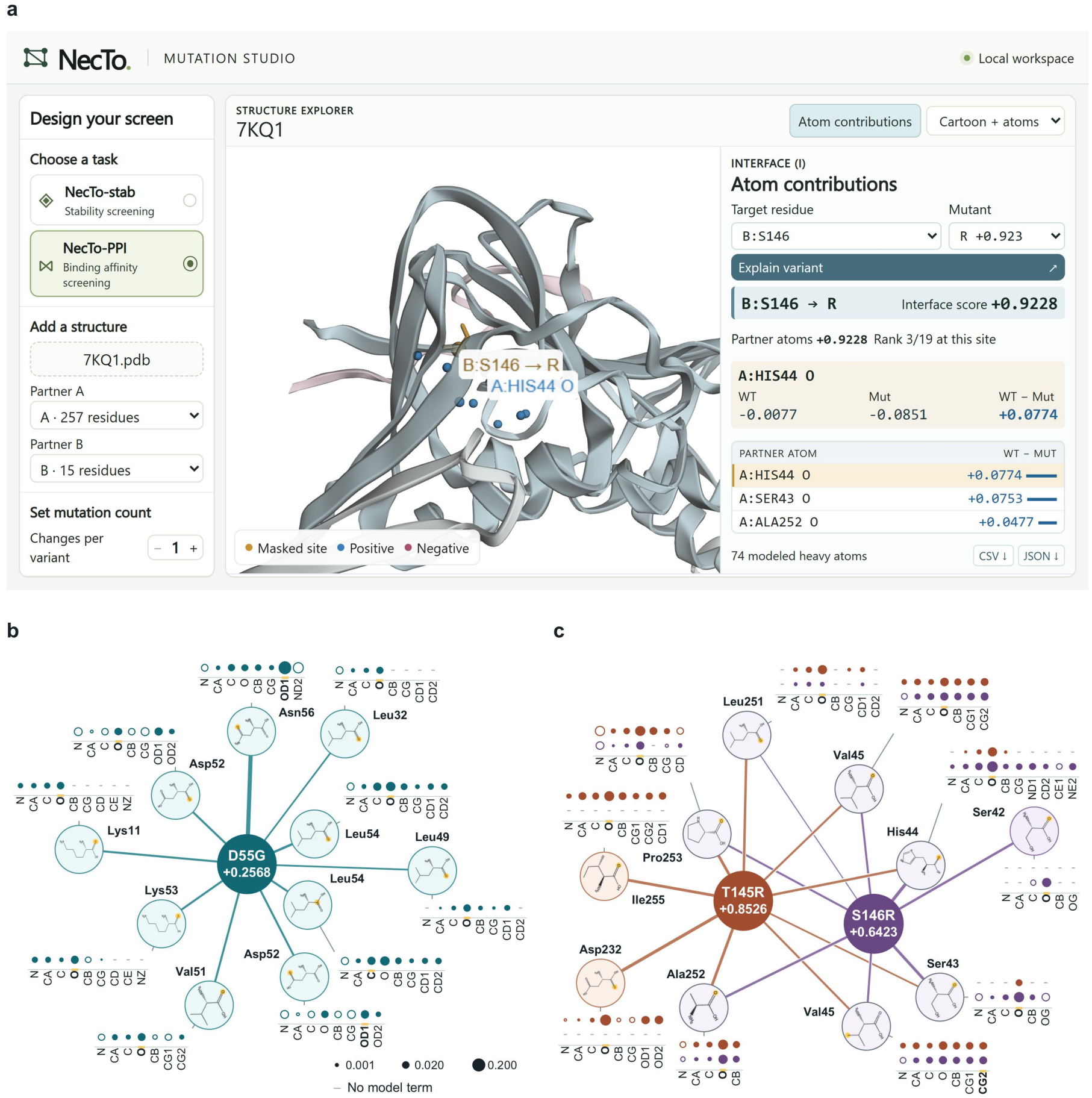
Mutation analysis web interface and atomic contributions to folding and binding scores. a The interface shows the score for S146R in the PCNA–p21μ reference complex (PDB 7KQ1, chain A, PCNA, and chain B, p21μ). Selecting the backbone carbonyl oxygen of His44 highlights its position and displays its reference and mutant scores and their difference. **b** The folding score for D55G in CI2 is broken down by surrounding atom using the structure of chain A in 7A1H. c The interface score for T145R/S146R in p21μ is shown separately for each site after both sites were masked together. Scores were averaged over p21μ chains B and D, each scored against the PCNA trimer (chains A, C and E). Orange and purple denote sites 145 and 146, respectively. The value at the centre of each site is the sum of all atomic score differences (wild type minus mutant) for that site. Yellow marks the ten atoms with the largest signed contributions. In c, atoms are ranked by the sum of their contributions to the two sites. Line length represents the shortest distance from the selected atom to a heavy atom of the wild-type target side chain. Distances in c are taken from chains A and B of 7KQ1. The dot arrays list all heavy atoms in each displayed residue. In c, the upper and lower rows correspond to sites 145 and 146, respectively. Filled and open circles indicate positive and negative contributions, respectively. A dash indicates that the model has no score term between that atom and the target site. Line width and dot area both increase with the square root of the absolute contribution. All scores are dimensionless model values. The structures of the free amino acids shown within the nodes are from the Periodic Table of Amino Acids. The folding^29^ and binding^27^ measurements are from the original experimental studies.

A stability screen of barley chymotrypsin inhibitor 2 (CI2) identified the more stable double mutant D55G/I57V. Subsequent measurements found folding free energies of −30.5 and −38.4 kJ mol⁻¹ at 298 K for the wild type and D55G, respectively. The authors proposed that glycine can more readily adopt the local left-handed backbone conformation^29^. On the wild-type structure^30^, NecTo gave D55G a folding score of +0.2568, with favourable contributions clustered in residues 52–58 (Fig. 5b). The backbone carbonyl carbon and oxygen of Leu54 favoured glycine. The Asn56 side-chain oxygen gave the largest favourable contribution (its score fell from +0.1909 to −0.0103), whereas the nitrogen in the same amide group favoured aspartate. Summing at residue level would partly cancel the two contributions. This is a retrospective illustration. The 7A1H structure occurs in the training data (Supplementary Method 5).

In the PCNA-binding experiments, T145R weakened binding of the p21μ peptide by about sevenfold, while S146R reduced the dissociation constant from 12.3 to 4.30 nM. Introducing both substitutions reduced it to 1.83 nM, giving about 6.7-fold higher affinity than the unsubstituted reference peptide^27^. The measurements show that the effect of T145R depends on the residue at position 146. We masked both sites together and calculated separate contributions from PCNA atoms (Fig. 5c). Under the joint mask, the contribution at position 145 was +0.8526, with favourable terms mainly from residues 249–255, including Pro253, and the Asp232 carbonyl oxygen. The contribution at position 146 was +0.6423, with favourable terms mainly from residues 40–46, particularly the His44 and Ser43 carbonyl oxygens. The His44 oxygen contributed favourably at both positions. Comparing structures of the complexes with each single substitution and with both substitutions would test whether contacts near the His44 carbonyl oxygen change in different sequence backgrounds.

## Discussion

NecTo uses the amino acid identities observed in structures to learn candidate preferences for individual environmental heavy atoms. Comparing candidates on the same structure exposes those preferences without requiring a mutant side-chain conformation. The D55G example illustrates the additional resolution: two atoms in the Asn56 amide group favour opposing candidates, and summing their terms at residue level would obscure that difference (Fig. 5b). Reconstruction from partner-residue totals recovered only part of this atom-level variation across 41 structures (Supplementary Fig. 4). Each atomic score difference describes how much the atom contributes to the model’s ranking and in which direction.

Native identity provides one label per site and no direct supervision for individual contacts. SelfNet learns site preferences, while InterNet assigns separate terms to visible heavy atoms, and a separate coupling covers masked neighbours (Fig. 1). The same scoring parameters must account for native identities across structures. Repeated observations of similar functional groups at different distances and orientations can therefore inform chemical preferences transferable across sites. At one site, a residue identity can reflect several factors at once, including backbone geometry, packing, exposure and local contacts. Comparing the same chemical groups across distinct site environments helps test what the model has learned from this shared signal.

A more favourable score in an intact complex can reflect better internal packing that persists when the partners separate. Restricting the score to cross-partner terms increased the binding correlation from 0.333 to 0.431 on the same structures with the same model weights (Fig. 2h). This comparison isolates the effect of the scoring rule on rank predictions. Testing conformational rearrangements between bound and unbound states would require information beyond the fixed reference structure. For folding, the same model used local contacts around the mutated sites, which may include both intra- and interchain contacts in the input structure. The performance comparison evaluates how closely these scoring rules reproduce experimental rankings across the two cohorts.

Training constrains the sum of the score terms, so different atomic contributions can compensate for one another. We therefore tested the dependence of score responses on contact geometry. Matching by chemical type and distance supported selectivity for retaining a donor in side-chain–backbone contacts and a larger response from contacting rings in T-shaped stacking. Aromatic contributions also followed different trajectories in T-shaped and cation–π contacts (Figs. 3 and 4 and Supplementary Fig. 3). Comparison with TMol showed agreement across six contact-class means. Salt bridges and T-shaped stacking had the largest mean magnitudes in both methods, and TMol attributed a larger share to T-shaped rings (Fig. 4g,h). These results support a relationship between learned scores and contact class. Establishing the physical interaction energy of an individual contact requires independent evidence. We matched partner atoms within protein structures by chemical type and distance where possible, using controls without the contact geometry of interest. The differences in the trajectories indicate that a ring’s score contribution depends on its partner and geometry. Agreement between NecTo and TMol at the class level leaves the interpretation of a single contact open.

The affinity measurements for p21μ establish a sequence-background effect for T145R^27^. The model assigns T145R and S146R favourable contributions mainly from different interface regions, with the His44 oxygen contributing to both (Fig. 5c). Comparing structures of complexes with the single and double substitutions could test whether contacts near His44 depend on the mutational background. Those structures would also reveal whether the two interface regions rearrange. The effect of His44 itself remains an open question. More generally, when candidates have similar total scores, comparing substitutions that retain or remove a functional group can help choose experiments that test a structural hypothesis as well as a predicted rank.

The model’s atomic resolution is currently limited to the environmental side of a contact. In the salt bridge in Fig. 3c, it localises the preference for a negatively charged candidate to a neighbouring lysine’s terminal nitrogen. The target side chain is masked, so the model cannot locate the corresponding atom after substitution. The present encoding defines atom roles within standard amino acids. Structure prediction and inverse folding can already incorporate non-protein context^31,32^. Extending atomic attribution to ligands would require a common chemical representation for protein and ligand atoms and a way to account for candidate side-chain and ligand conformations. Whether the resulting preferences transfer across molecules is an open question with implications for designing pockets that distinguish related ligands or substrates.

## Methods

### Datasets

Training set. We collected protein structures from four sources. The Protein Data Bank (PDB)^15^ provided the chains used to train ProteinMPNN^8^ and additional multichain structures from Proteina-Complexa^16^. PLINDER provided receptors from protein–ligand complexes^17^. We used predicted monomers from the AlphaFold Protein Structure Database, as selected for La-Proteina^18,19^. Teddymer represents contacting domains in predicted monomers as separate chains^16^. For each residue, we retained coordinates and validity flags for up to 14 heavy atoms. Merging duplicate records yielded 1,399,244 structural inputs, of which 1,280 were held out to monitor sequence recovery. After excluding 116,755 inputs that shared a parent structure, source group or sequence cluster with a held-out structure, the training set contained 1,281,209 structures. We clustered sequences at identity thresholds of 95%, 90% and 70%, requiring each alignment to cover at least 90% of both sequences^33^. Folding and binding free-energy data. Folding measurements came from MegaScale^34^, S669^35^, M1261, PTMul^36^, FireProt^37,38^ and ThermoMutDB^39^. We used the GeoStab distributions of S669 and M1261^40^. Supplementary Method 2 describes the benchmark cohorts and score comparisons. We mapped substitution sites to the wild-type reference sequence and structure. We defined experimental backgrounds by reference sequence, measurement endpoint and experimental conditions, and averaged replicate measurements of the same variant within each background. This yielded 367,659 background–variant pairs across 1,114 experimental backgrounds. We aligned the sign conventions for free-energy changes across sources so that higher values indicated greater folding stability after mutation. A further 17 records reported only absolute folding free energies^41^ and were included only in the dataset overview.

Binding data came from SKEMPI 2.0 and AB-Bind^22,23^. After excluding measurements reported only as upper or lower bounds, we retained 4,436 and 855 observations, respectively, for a total of 5,291. For records reporting dissociation constants, we calculated the change in binding free energy as 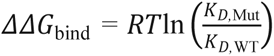, where R is the gas constant and T is the absolute temperature of the experiment. For AB-Bind, we used the reported free-energy changes. We ranked experimental observations in both datasets by −ΔΔG_bind_, with higher values indicating stronger binding. The same variant in the same structure received a single predicted score, and each experimental observation was retained separately.

#### Data for interpretability analyses

To examine how the site environment affects self-energy, we used relative solvent accessibility (RSA) to select buried sites (RSA ≤ 0.05) and surface sites (RSA ≥ 0.25)^42,43^ from the 763 held-out structures with site-level scores. We matched buried and surface sites within the same chain using 30° bins for the backbone φ and ψ dihedral angles. This yielded 756 structures with matched sites for comparison.

Classification of native contacts. We selected one chain from each of 198 experimental structures spanning 196 sequence clusters and annotated six classes of non-covalent contact by atom type and geometry. We identified hydrogen bonds from the donor–acceptor distance and bond direction. We classified a hydrogen bond as side-chain–side-chain when both atoms belonged to side chains, and as side-chain–backbone when one atom was a backbone carbonyl oxygen or amide nitrogen. For salt bridges, we selected the closest pair comprising a carboxylate oxygen of aspartate or glutamate and a positively charged side-chain nitrogen of arginine or lysine (2.42–3.30 Å). For non-polar packing, we selected the closest pair of non-polar carbon atoms on the two side chains (3.25–4.02 Å). We identified T-shaped π–π contacts from the distance between the aromatic ring centres and the angle between the ring planes (≥60°). We identified cation–π contacts from the height of the positive charge centre above the aromatic ring plane and the distance from its projection in that plane to the ring centre. For comparisons of atomic scores, we selected control partners at the same target site or at other matched sites in the same chain. Controls had the same chemical type and a similar distance but did not meet the criteria for the contact class. Supplementary Method 4 details the contact definitions and independent geometry checks.

We also used mutation experiments on CI2^29^ and the PCNA–p21μ reference system^27^ to illustrate the atomic decomposition of folding and binding scores.

### Model architecture

#### Structural inputs and residue encoding

NecTo retains the backbone of the target site and masks its amino acid identity and side chain. It constructs a virtual Cβ from the backbone N, Cα and C atoms to give all candidates a common spatial reference. The residue graph connects each residue to up to 48 neighbours selected by Cα distance^8^. For each edge, radial basis functions encode the 25 distances between the N, Cα, C, O and virtual Cβ atoms of one residue and those of the other. Each edge also records relative sequence position and chain membership. The encoding incorporates the identities of visible residues and the elements and geometric features of their side-chain atoms. Four message-passing layers produce 320-dimensional representations of individual residues and residue pairs.

SelfNet (site self-energies of candidate amino acids). SelfNet encodes the chemical structure of the candidate amino acid and the geometry of the target site separately. For each of the 20 standard amino acids, we generated one reference conformer of the free zwitterion using RDKit’s ETKDGv3^44^ and optimised it with the MMFF94s force field^45^. Each conformer is represented as a heavy-atom graph. Node features include element, formal charge, aromaticity and chirality. Edge features include bond type and intramolecular distance. After two rounds of message passing, the atomic features are pooled into a 64-dimensional vector that is shared across all sites for a given candidate.

The 13 components of the site vector x_i_ comprise residue counts within 8, 10 and 12 Å of the virtual Cβ, residue counts in each of two hemispheres within 13 Å, the sines and cosines of backbone φ and ψ, the normalised distance to the centre of the structure, a constant term and two solvent-exposure features. The latter two features rescale the accessible area of the same reference sphere in two ways. The area is estimated from the fraction of 960 directions that are accessible after masking the target side chain. We concatenate (⊕) the 64-dimensional candidate vector z_s_ with x_i_ and pass the result through two SiLU hidden layers with 128 and 64 units, respectively, to obtain a scalar. We add the candidate-specific bias b_s_ and negate the result to obtain the self-energy

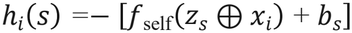

#### InterNet (contributions of individual visible environmental atoms)

For each visible neighbour, InterNet processes individually the backbone and side-chain heavy atoms less than 10 Å from the target virtual Cβ. For atom a, the model concatenates the 320-dimensional encodings of the target residue and the residue containing a with the atom’s 8-dimensional element encoding, 16-dimensional chemical-position encoding, three-dimensional coordinates in the target backbone frame and 16-dimensional radial basis encoding of its distance to the virtual Cβ. The chemical-position encoding distinguishes a backbone carbonyl oxygen from a side-chain carboxylate oxygen within the same residue.

These 683 features form the vector u_ia_. Backbone and side-chain atoms share two SiLU hidden layers with 128 units each, which yield 19 coefficients. The 19 orthonormal columns of matrix Q map these coefficients to atomic contributions for the 20 candidates. For distance d in ångströms, the weight w(d) is 1 for d ≤ 8, 0 for d ≥ 10 and 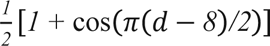 in between. Let d_ia_ be the distance from atom a to the virtual Cβ of site i, and let c_ia_ be the vector of contributions indexed by candidate. Each atom’s contributions sum to zero over the 20 candidates. The set of 20 standard amino acids is denoted by.

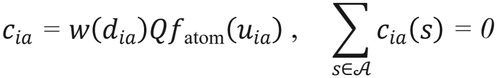

#### Score aggregation and coupling between sites

Following a scoring formulation used in fixed-backbone protein design^12^, the score for a candidate at a single masked site is its SelfNet self-energy plus the sum of the atomic contributions in the corresponding InterNet column. At residue 101 of chain B in 1VFB (Fig. 1), tyrosine has a self-energy of 1.435, and the 208 atomic contributions sum to −4.306, giving a total score of −2.871. The difference between two columns in a given row gives that atom’s contribution to the score difference between the two candidates.

When several sites are masked together, a separate 20 × 20 coupling matrix J_ij_ is calculated from the edge representation for each pair of masked sites i and j that are mutual graph neighbours. Averaging the forward matrix and the transpose of the reverse matrix makes the score independent of site order. Let M be the set of masked sites, A_i_ the set of visible heavy atoms included for site i, and P the set of unordered pairs of coupled sites. Equation (1) sums the self-energies, atomic contributions and pairwise couplings for a combination of candidates s, counting each pair of sites once. The total score is dimensionless, and a lower score indicates a stronger model preference for that combination.

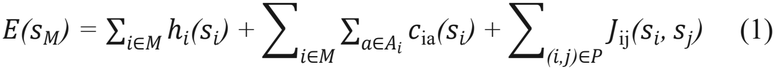

### Training

For self-supervised training, we used the amino acid identities observed in each structure as labels. Training updates were divided equally among four tasks that masked a single site, a pair of spatially adjacent sites, a randomly selected 15–50% of valid sites, or all valid sites. Original PDB chains, additional PDB structures, PLINDER receptors, AlphaFold monomers and Teddymer domain pairs were sampled in proportions of 30%, 10%, 10%, 25% and 25%, respectively. Within each source, sampling was stratified by structure length and chain count, with common sequence families given lower sampling weights. During training, we added zero-mean Gaussian noise with a standard deviation of 0.2 Å to the coordinates of the backbone and visible side chains.

We trained the model using sitewise conditional pseudolikelihood^46,47^. The structure was encoded once for a given set M of masked sites. When calculating the conditional score ε_i_(s) of candidate s at site i, we fixed the other masked sites at their native identities y_j_ in the coupling terms. N_i_ denotes the set of neighbours that form valid masked-site pairs with i. Normalising the exponentiated negative scores over the 20 candidates gives the conditional probability

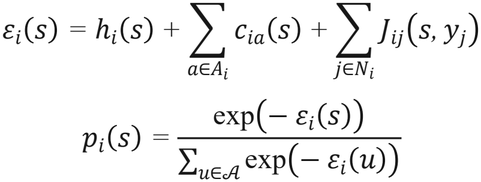

For a batch of B structures, M_b_ is the set of masked sites in structure b and p_bi_(y_bi_) is the probability of the native amino acid. We calculated the negative log-likelihood by averaging over masked sites within each structure and giving each structure equal weight in the batch. R_K_ is the mean square of all predicted residue-pair coupling parameters.

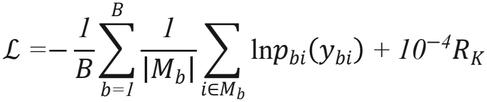

We used the AdamW optimiser^48^ with 16 structures per step and a random seed of 42. The learning rate increased linearly to 3 × 10^−4^ over the first 1,000 steps, then decayed on a cosine schedule to 3 × 10^−5^ at step 100,000 and remained at that value until training ended. We recorded the conditional negative log-likelihood on fixed masking tasks every 10,000 steps and selected the model at step 150,000 on the basis of the inverse-folding negative log-likelihood. To test the effect of homologous structures on prediction, we also filtered the training set by sequence similarity and parent-structure relationships. We retrained on the 931,591 retained structures using the same initial parameters and training settings.

### Inference

We masked all substitution sites simultaneously on the same wild-type structure and encoded the structure once. We read out the atomic contributions and site-pair coupling terms for the wild-type identity w_i_ and the mutant identity m_i_, and calculated each difference as wild type minus mutant. We defined both interaction scores on structural grounds. Let A_t_ and P_t_ denote the site–atom pairs and pairs of substitution sites included for task t, respectively. The interaction score is

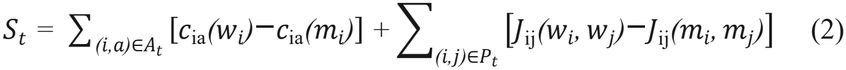

#### Folding score

For each substitution site, A_F_ contains all pairs between that site and visible heavy atoms in its graph neighbourhood that lie less than 10 Å from the site’s virtual Cβ. P_F_ contains pairs of substitution sites that are graph neighbours of each other, with each pair counted once. A higher score predicts greater folding stability after mutation.

#### Binding score

On the intact bound complex, we selected cross-partner interactions using the experimentally defined partner identifiers g. Here g(i) and g(a) identify the partners containing site i and atom a, respectively. The two sets are

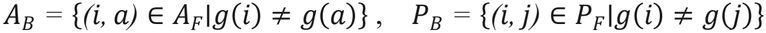

We substituted A_B_ and P_B_ into equation (2). A higher score predicts stronger binding after mutation. For both folding and binding scores, differences in atomic contributions can be mapped back onto the wild-type structure.

#### TMol force-field control

We used TMol 1.0.0^24^ for fixed force-field scoring with the default beta2016 energy function^25^ and its original weights. In the wild-type structure, residues within 10 Å of the heavy atoms at the substitution sites defined the region for side-chain optimisation. The wild type and the full mutant carrying all substitutions were processed separately, each undergoing identity-constrained side-chain repacking followed by one four-stage Cartesian FastRelax cycle^49,50^. The backbone, atoms outside the optimisation region and the relative rigid-body positions of the partners were held fixed. The folding score was the optimised wild-type total energy minus the optimised mutant total energy, with the default amino acid reference terms retained. For binding, we subtracted the energies of the two independently optimised, separated partners from the complex energy before taking the wild-type minus mutant difference. We ran three independent trajectories per variant and took the arithmetic mean of the energy differences. A higher score predicted a more favourable substitution. We retained native TMol score units without converting them to kcal mol⁻¹. The experimental free-energy labels from this evaluation were used neither to fit a predictor nor to fit energy-term weights. We defined this protocol for the present study. Supplementary Method 6 gives the software version and details of structure preparation, sampling and acceptance checks.

### Evaluation metrics

Benchmark comparators. In addition to NecTo and TMol, both benchmarks included PottsMPNN^10^, ProteinMPNN^8^, ESM-IF1^51^, FoldX^20,21^, COORDinator^52^, MIF^53^, SaProt^54^, ProSST-4096^55^, ESM-2^56^ and ESM-1v^57^. The folding benchmark also included Pythia^58^, VenusREM^59^ and StructureDCA^60^. The binding benchmark also included FAMPNN^9^, Caliby^61^ and CarbonDesign^62^. Supplementary Methods 2 and 6 describe the benchmark scoring protocols.

#### Sequence recovery and mutation ranking

Figure 1 compares candidates by their conditional probabilities. Figure 2e tracks training using the negative log conditional probability of the native amino acid (NLL). We first averaged over masked sites within each structure, then gave each structure equal weight, and plotted the mean for each 10,000-step interval. In Fig. 2c,d, we evaluated mutation ranking on the observations shared by all 15 methods. Each experimental background had at least three observations, and both the experimental values and the predictions of every method varied within that background. For each background b, we ranked the experimental values y and the predicted scores S separately, assigning tied values their average rank. The within-background Spearman rank correlation coefficient (SPCC) is ρ*_b_* = corr(rank*_b_*(y), rank*_b_*(*S*)), where corr denotes the Pearson correlation coefficient. We weighted each background in the set B of eligible backgrounds by its observation count n_b_

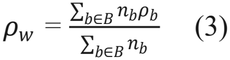

#### Standardised correlations and errors

We converted the experimental values and the predicted scores separately to z-scores using their respective means and population standard deviations within each background. We pooled the z-scores across backgrounds to calculate the Pearson correlation coefficient (PCC) and the root mean square error (RMSE). In the equation below, z_k_ and ẑ_k_ are the experimental and predicted z-scores, respectively, for observation k, and N is the number of shared observations.

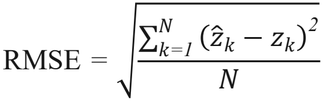

#### Stratified and paired comparisons. We searched the training sequences with MMseqs2^63^

In Fig. 2f, we grouped observations by sequence identity over the aligned region (no qualifying hit, 30% to <70%, 70% to <100%, or 100%). A qualifying hit required ≥30% identity, ≥90% query coverage and an E-value ≤10^−3^. For folding, we used the best hit. For binding, we used the lowest identity among the best hits for the required chains and assigned the observation to the no-hit group if any required chain lacked a hit. We calculated weighted SPCC in each group. In Fig. 2c,d, we paired NecTo with PottsMPNN for folding and FoldX for binding (Supplementary Method 2). In Fig. 2g, we calculated the paired difference as the weighted SPCC of the model retrained on the filtered set minus that of the original model. Figure 2h compares the total-score difference with the interaction score from equation (2) on the same mutations. We resampled blocks of related proteins or complexes, using 5,000 replicates for folding and 10,000 for binding. The 2.5th and 97.5th percentiles defined the 95% interval. For binding strata with fewer than 10 blocks, we report only point estimates. The main text also reports SPCC with equal weight per protein for folding, after first weighting by observation count within each protein, and SPCC stratified by the number of substitution sites for binding.

#### Site self-energy and contact selectivity (Fig. 3)

We centred the self-energy of candidate s at site i on the mean over all 20 candidates, giving 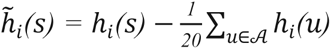 We compared mean self-energies at matched surface and buried sites (surface minus buried), weighting structures equally. Candidate separation was the mean absolute self-energy difference across all 190 candidate pairs. For the native candidate, the candidate that removed the chemical group and the candidate that retained it, we summed the signed contributions over the partner residue, the specified atom or the six ring carbons. The contact response was the score for the group-removing candidate minus that for the group-retaining candidate. For comparisons across sites, we subtracted the mean control response from the observed response. For comparisons at the same site, we calculated the proportion of controls whose absolute response was smaller than the absolute observed response, counting ties as one half.

#### Contributions at native contacts (Fig. 4)

At each checkpoint, we examined the same contacts and read out the contribution of atom a to the native amino acid w_i_, denoted by c_ia_(w_i_). Let G denote the specified atom or the six ring carbons and V the set of all scored heavy atoms in the partner residue. For the contribution magnitude U_G_, we first summed the signed contributions and then took the absolute value. For the percentage contribution Q_G_, we took the absolute value of each atomic contribution before summing

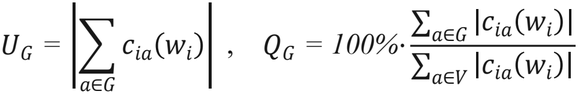

At each checkpoint, we first averaged contacts within each structure, then structures within each sequence cluster, and finally gave each cluster equal weight. To compare lysine contacts with partners of like and opposite charge, we used the mean signed contribution of the partner’s terminal nitrogen or carboxylate oxygen.

Force-field comparison at native contacts (Fig. 4g,h). We used TMol and the original beta2016 weights^24,25^ on 12,906 directed contacts from 197 structures and 195 sequence clusters. We preserved the deposited coordinates of observed heavy atoms, completed missing atoms and optimised hydrogen placement. For five incomplete prolines, the workflow placed template atoms by proper least-squares alignment of observed anchors^64,65^. No Cartesian minimisation was applied. We summed nine weighted non-bonded terms between atoms of the target side chain and the partner, assigning hydrogens to their bonded heavy atoms. We used the same visible partner heavy atoms and aggregation as for NecTo. Magnitudes are in the native score units of each method. Pearson’s r was computed across the six pairs of class means.

#### Atomic attribution of mutation scores (Fig. 5)

We calculated the difference in each atomic contribution as wild type minus mutant, *Δc_ia_ = c_ia_(w_i_)* − *c_ia_(m_i_)*. A positive value indicates that the atom favours the mutant. The value at the centre of each site is the sum of its atomic score differences. Panels b and c highlight the 10 atoms with the largest signed differences. For the double mutant, we ranked each atom by the sum of its differences at the two sites and gave the two structural copies of p21 equal weight when averaging.

## Data availability

Methods and Results identify the training and benchmark sources and PDB accessions. Cohort identifiers, processing details and derived data are hosted in the NecTo GitHub repository (https://github.com/Showmake2/NecTo). Releases contain the larger derived datasets. The repository and release assets will be made public at submission.

## Code availability

The NecTo GitHub repository (https://github.com/Showmake2/NecTo) hosts the model code, checkpoints, Mutation Studio and reproduction workflows. The necto-reproduce skill (.agents/skills/necto-reproduce/SKILL.md) documents setup, versioned assets, numerical reproduction of Results 2–5 and inference.

## Acknowledgements

We thank the Biological & Medical Engineering Core Facilities (Beijing Institute of Technology) for providing advanced equipment.

