## Supplemental Data 1 for "Atom-level attribution of protein mutation scores for folding and binding"

### Supplementary Information

#### Supplementary Table 1 | Effect of site self-energy on mutation $\Delta\Delta G$ ranking

We held the NecTo weights fixed and compared interaction scores with and without self-energy on the same mutation records. For folding, we added folded-state site self-energy to local atom interactions and couplings between neighbouring masked sites. For binding, we added the site self-energy difference between the complex and its separated partners to cross-partner atom interactions and site couplings. Each term was computed as wild type minus mutant.

| Task | Records / backgrounds | Interactions | With self-energy | Δ weighted SPCC [95% interval] |
| --- | --- | --- | --- | --- |
| Folding | 366,334 / 664 | 0.66674 | 0.64372 | −0.02302 [−0.02516, −0.02101] |
| Binding | 5,089 / 255 | 0.43062 | 0.40332 | −0.02730 [−0.06249, −0.01234] |

SPCC is the mean of the within-background Spearman correlations, weighted by the number of eligible observations. The difference is the SPCC with self-energy minus the interaction-only SPCC. The 95% intervals were calculated by paired bootstrap resampling of related-protein groups, with 5,000 resamples for folding and 10,000 for binding.

Adding the learned site self-energy worsened the ranking of mutation $\Delta\Delta G$ values on both benchmarks.

For binding, the intact-complex total score gives 0.333 in Fig. 2h. The value of 0.40332 in this table uses cross-partner interactions plus the difference in site self-energy between the complex and the separated partners.

### Supplementary Fig. 1 Sensitivity of mutation rankings to score terms, data sources and weighting

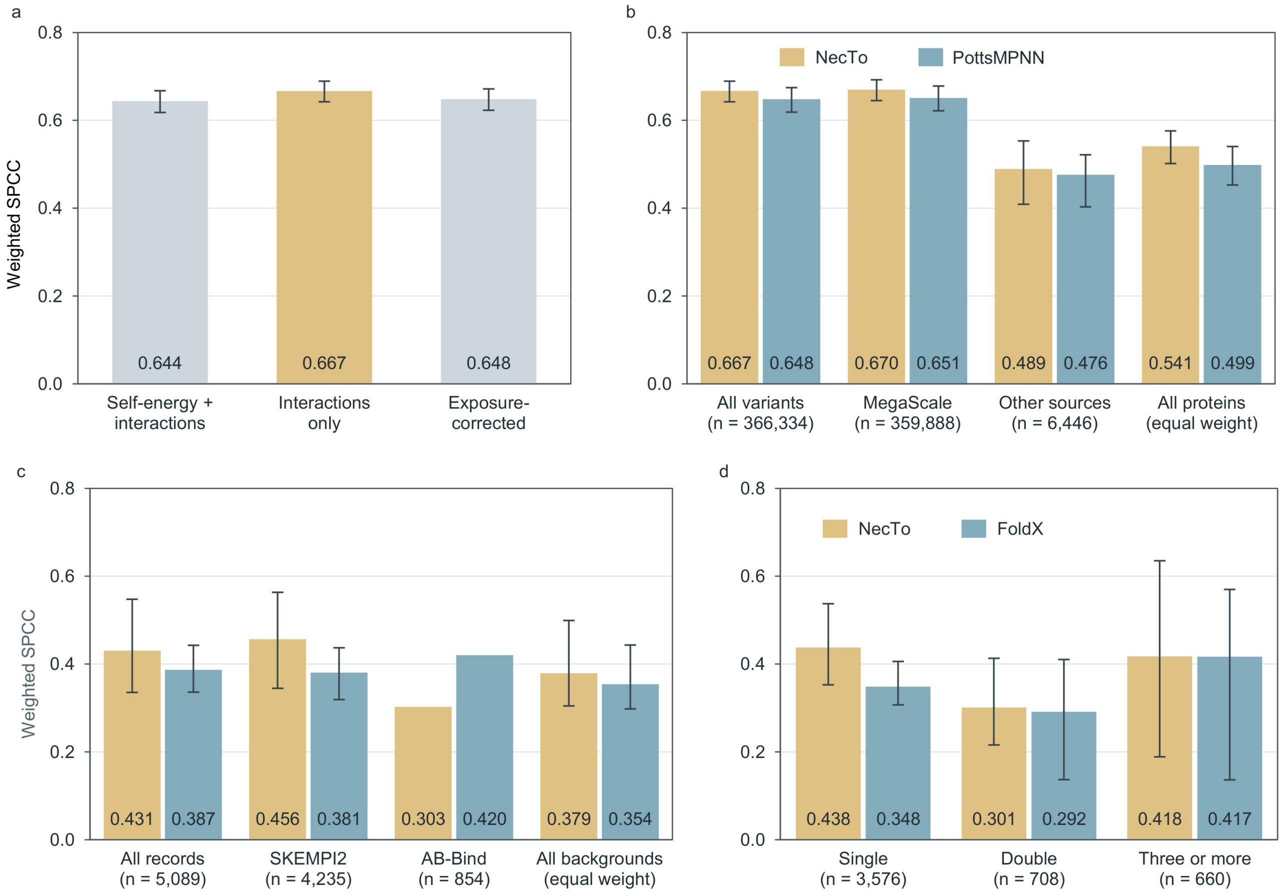



a, Three scoring rules on the common folding cohort (366,334 records). The exposure correction subtracts the wild-type minus mutant self-energy difference at a fully exposed reference site from the total score. b, Folding rankings of NecTo and PottsMPNN for all records, MegaScale and the other sources. The first three groups weight backgrounds by record count. The last weights proteins equally after averaging backgrounds within each protein by record count. c, Binding rankings of NecTo and FoldX on the common cohort (5,089 observations), SKEMPI 2.0 and AB-Bind. The first three groups weight backgrounds by observation count and the last weights them equally. d, Ranks were recalculated within each substitution-count stratum. Eligible backgrounds had at least three shared observations and variation in the experimental values and both scores. Bars in d weight each within-background Spearman correlation by the eligible observation count in that stratum. Error bars are pointwise 95% intervals from paired resampling of related protein or complex blocks (5,000 folding and 10,000 binding resamples). Only point estimates are shown for the seven AB-Bind blocks.

### Supplementary Fig. 2  Candidate self-energy differences and residue volumes at buried and surface sites

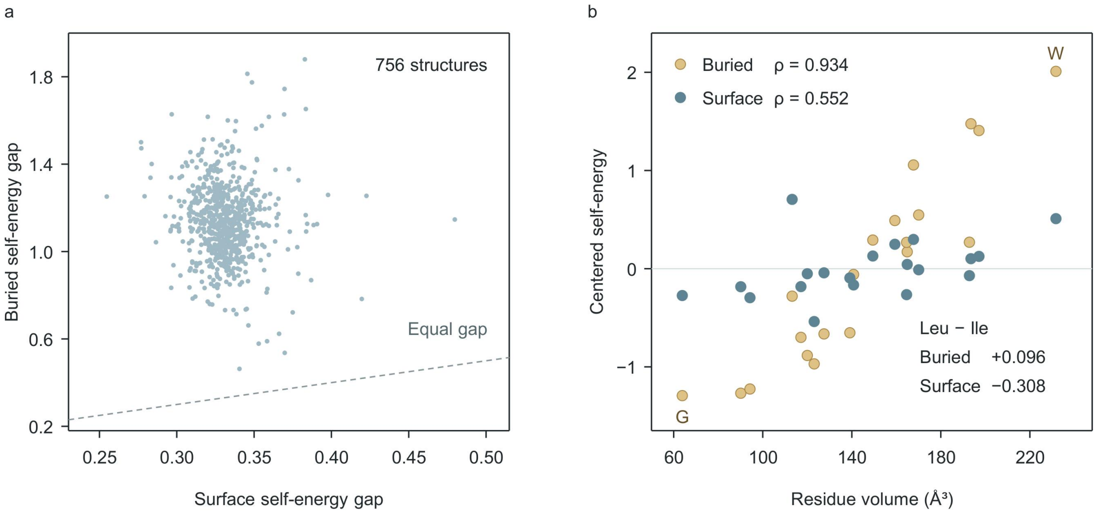


a, At each site, the mean absolute self-energy difference was calculated across all 190 pairs of candidate amino acids. Buried and surface sites were matched within chains in 30° backbone dihedral-angle bins. Each point represents one structure ($n = 756$). The x and y axes show surface and buried means on different scales. The dashed line marks equality. b, Structure-weighted mean centred self-energy for each candidate plotted against residue volume, with equal weight per structure. The Spearman correlation ($\rho$) is calculated across the 20 amino acids. The inset gives the mean Leu-minus-Ile self-energy difference (+0.096 at buried sites and −0.308 at surface sites).

### Supplementary Fig. 3 Atomic score responses for six contact types and matched controls

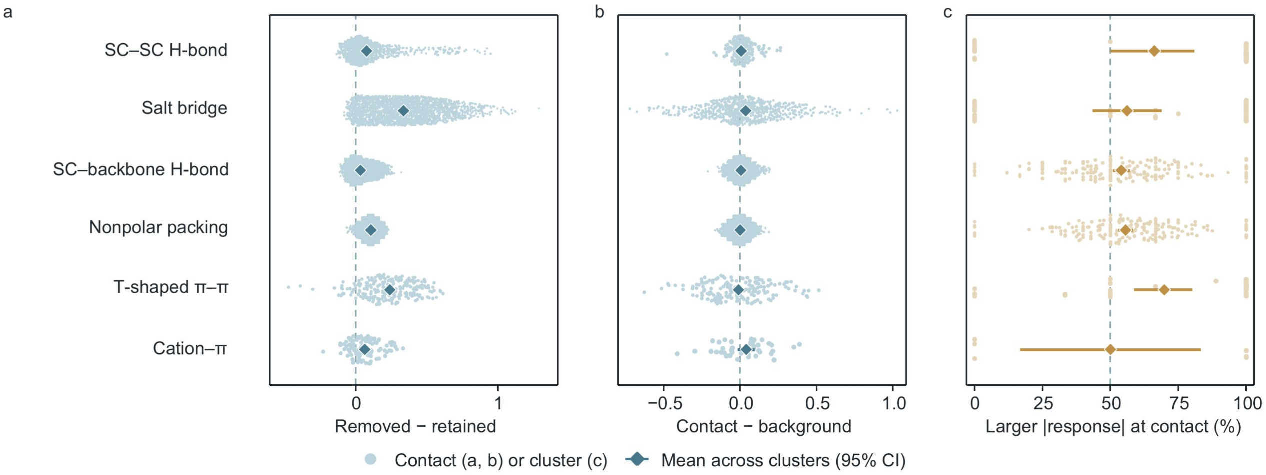


a, The signed response is the score for the group-removing candidate minus the score for the group-retaining candidate. Hydrogen bonds, salt bridges and nonpolar contacts use one partner atom. Aromatic contacts use the signed sum across six ring carbons. b, Contact response minus the mean for matched sites elsewhere on the same chain. c, Percentage of matched partners at the same site with an absolute response smaller than that of the contact, counting ties as one-half. The 198 structures span 196 sequence clusters. The distance tolerance is 2 Å in b and c. Pale points represent directed contacts in a and b and sequence clusters in c. Diamonds are equally weighted cluster means. Error bars show pointwise 95% intervals from 5,000 cluster resamples. Eligible directed contact counts in a/b/c were 1,310/220/40 for side-chain–side-chain hydrogen bonds, 2,289/806/77 for salt bridges, 4,100/3,039/1,610 for side-chain–backbone hydrogen bonds, 18,686/10,879/2,606 for nonpolar packing, 245/169/66 for T-shaped π–π contacts and 108/39/6 for cation–π contacts.

### Supplementary Fig. 4 Reconstructing atom contributions from the partner-residue score

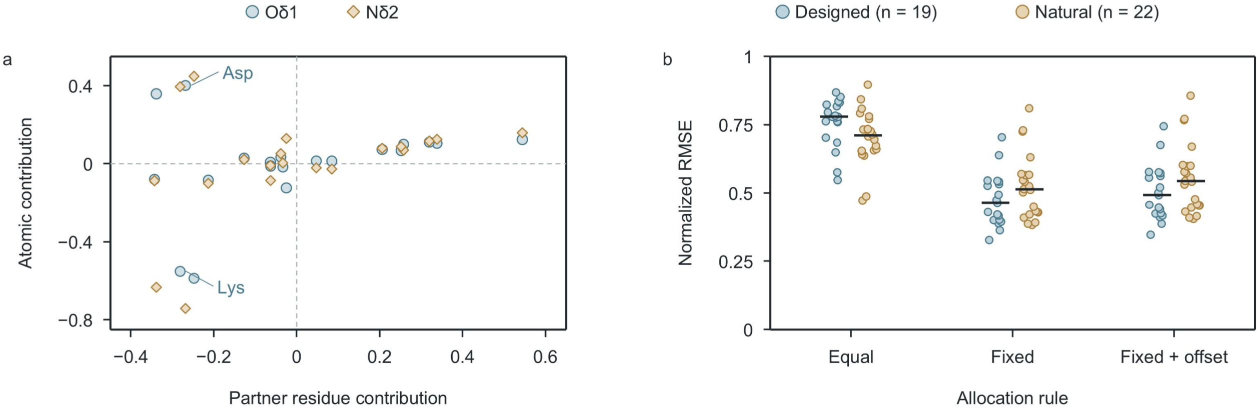


a, Arg41 was masked in NovoTag657 (PDB 11MQ). For each candidate, the x axis shows the sum over the eight visible heavy atoms of partner Asn50. The y axis shows the contributions of its carbonyl oxygen Oδ1 (circles) and amide nitrogen Nδ2 (diamonds). Asp and Lys are labelled at their Oδ1 values. b, Atom contributions were reconstructed from the partner total for each held-out amino acid. The rules divide the total equally, fit a fixed share for each atom or fit an atom-specific share and intercept. The latter two rules use the other 19 candidates for fitting. Points represent individual structures (19 designed and 22 natural proteins) and horizontal lines mark medians. RMSE is normalized by the variation of atom scores across candidates within each structure.

### Supplementary Table 2  Signed partner-atom contributions in matched lysine contacts

Each row pairs two direct contacts (terminal-atom distance ≤4 Å) from the same structure and chain. At each masked Lys, we read the contribution of the partner Lys terminal nitrogen or Asp/Glu carboxylate oxygen to the native Lys score. The two contacts in each of the four pairs involve different target lysines.

| PDB/chain | Target / like-charge partner | Score | Target / opposite-charge partner | Score | Difference |
| --- | --- | ---: | --- | ---: | ---: |
| 1JH6 A | Lys5 / Lys160 NZ | +0.109 | Lys24 / Glu20 OE1 | −0.428 | +0.536 |
| 1MBN A | Lys87 / Lys145 NZ | +0.206 | Lys133 / Glu6 OE2 | −0.345 | +0.551 |
| 1ZY4 A | Lys952 / Lys956 NZ | +0.337 | Lys934 / Glu941 OE2 | −0.588 | +0.925 |
| 3CQ0 A | Lys122 / Lys118 NZ | +0.152 | Lys129 / Asp133 OD1 | −0.247 | +0.400 |
| Mean | | +0.201 | | −0.402 | +0.603 |

The paired difference is the like-charge score minus the opposite-charge score. The four structures belong to distinct sequence clusters. Their mean paired difference is +0.603 model units. This direct-contact comparison is descriptive. The accompanying workbook gives the distances and full-precision scores for these four pairs and lists all 59 prespecified pairs. Of the 55 pairs in the >4 to 6 Å stratum, 51 have both scores.

For Supplementary Table 2, we matched Lys–Lys to Lys–Asp/Glu terminal contacts one to one without replacement within structures. Endpoint occupancy had to be ≥0.50 and both carboxylate oxygens had to be present. Distances were measured between Lys Nζ atoms or from Lys Nζ to the nearest carboxylate oxygen. Within distance strata (≤4 Å or >4 to 6 Å), paired distances could differ by ≤0.5 Å and corresponding endpoint RSA values by ≤0.15. We first maximized the pair count, then the number sharing a target Lys, and finally minimized normalized matching differences. At step 150,000, we masked target Lys and read the signed partner-atom contribution to its Lys candidate score. The table lists the four direct-contact pairs individually. Paired differences are Lys–Lys minus Lys–Asp/Glu. Intervals in the more distant stratum used 20,000 paired sequence-cluster resamples (seed 20261128).

#### Supplementary Method 1 Training structures, partitioning and sampling

The final pool comprised 336,665 inputs from the ProteinMPNN PDB training-chain list (2 August 2021 snapshot), 35,746 additional multichain PDB inputs, 54,434 PLINDER receptors, 344,243 AFDB monomers and 510,121 Teddymer domain pairs[1–5]. For additional PDB entries, we used the listed chains from the first coordinate model of the asymmetric unit. AFDB monomers came from the La-Proteina list for AFDB v4. Teddymer pairs required a cluster of at least two members, an interface spanning more than ten residues, mean interface predicted aligned error below 10 Å and mean interface pLDDT above 70.

We merged records only when sequences, coordinates, missing-atom patterns and identifiers all agreed. From each of the five lists we held out 256 inputs, stratified by valid residue count (seed 7301). For each of the additional PDB and PLINDER lists, we first selected 64 multichain inputs and then drew 192 from the remaining eligible inputs. We excluded a training candidate if it shared a parent structure or source group with a held-out input, or if any of its chains clustered with a held-out chain at any of the three identity thresholds (95%, 90% or 70%)[6].

For Fig. 1d, we sampled with replacement within each source, stratifying by valid residue count in bins of 64 and by chain count (1, 2, 3–4 or ≥5). For each structure, we averaged the training-pool occurrence counts of its 95%-identity sequence clusters, weighting each by its fraction of the structure’s valid residues. The reciprocal of this average gave the structure’s sampling weight within its stratum.

Conditional NLL on the four fixed masking tasks was archived every 10,000 steps for 763 of the 1,280 held-out inputs. These comprised 762 primary structures from AFDB, Teddymer and PLINDER and one auxiliary PDB structure. The dashed line in Fig. 2e uses window-averaged NLL from the training batches.

#### Supplementary Method 2 Mutation benchmarks, homology filtering and score comparisons

For folding, we averaged replicate measurements and replicate predictions separately for each variant within an experimental background. Of 795 registered wild-type structural inputs, 601 contributed to the common cohort in Fig. 2c, which comprised 366,334 background–variant pairs across 664 experimental backgrounds, including 359,888 pairs from MegaScale[7]. For binding, we retained individual observations. The 5,291 quantitative observations mapped to 4,697 distinct structure–variant scoring entries across 264 structural contexts. The common cohort in Fig. 2d comprised 5,089 observations across 255 experimental backgrounds.

Both tasks included PottsMPNN, ProteinMPNN, ESM-IF1, FoldX, COORDinator, MIF, SaProt, ProSST-4096, ESM-2 and ESM-1v[1,8–16]. Folding also included VenusREM, Pythia and StructureDCA[17–19]. Binding also included FAMPNN, Caliby and CarbonDesign[20–22]. We aligned score directions according to each method’s definition. Binding comparators had to cover all 5,291 quantitative observations before the common-cohort criteria were applied.

For the inverse-folding binding comparators in Fig. 2d, PottsMPNN used its native directed Potts Hamiltonian with all substitutions applied simultaneously. For each state, the mutation score was the wild-type energy minus the mutant energy. We subtracted the sum of the two separated-partner mutation scores from the bound-complex mutation score. ProteinMPNN used the mutant minus wild-type mean log likelihood over valid residues of the complete complex, using the same decoding order for the two sequences. ESM-IF1 retained the backbone coordinates of the binding partners and summed mutant minus wild-type full-target-chain log-likelihood differences over the chains carrying substitutions, placing each target chain first in the multichain input.

COORDinator used the wild-type minus mutant Potts energy of the complete complex, with simultaneous substitutions, reciprocal interaction terms averaged and self terms counted once. FAMPNN used its native single-substitution or multiple-substitution scoring routine on the complete complex, with sequence-only scoring disabled, 50 side-chain diffusion steps, a step scale of 1.5 and a deterministic seed for each scoring entry. CarbonDesign evaluated the native MRF score difference, mutant minus wild type, separately for each physical chain carrying substitutions and summed these chain scores. All six methods used the registered wild-type input structures and checkpoints.

For the folding comparisons in Supplementary Fig. 1, each background retained its experimental source. For the protein-weighted estimate, correlations were first averaged by observation count across backgrounds sharing a reference sequence and then averaged equally across proteins. Binding backgrounds were reassessed for eligibility within each source and substitution-count stratum. Paired resampling used the same blocks for both methods in each stratum. Each error bar in Supplementary Fig. 1 describes one method. For the head-to-head contrasts in Fig. 2c,d, we sampled 295 related-protein blocks with replacement for folding (5,000 resamples) and 65 related-complex blocks for binding (10,000 resamples). We recomputed both methods’ observation-weighted SPCC on each shared draw and used the 2.5th and 97.5th percentiles of the paired differences as the 95% intervals. NecTo minus PottsMPNN was +0.019 [0.007, 0.032] for folding. NecTo minus FoldX was +0.043 [−0.041, 0.133] for binding.

##### Supplementary Method 2 (continued) Retraining filters and scoring controls

For retraining in Fig. 2g, MMseqs2[23] searched 1,451 distinct queries from folding structures, binding-partner chains and verified full-length source sequences against 2,082,388 training sequences. Hits required ≥30% identity, ≥80% coverage of both sequences and $E \leq 10^{-3}$. We removed an entire input if any chain matched or if its parent matched an evaluation parent directly. We also removed inputs sharing a parent with a directly removed input and those with incomplete parent provenance. We retained the monitoring set, recalculated sampling weights for the 931,591 remaining inputs and retrained from the same initial parameters with seed 42. Identity stratification in Fig. 2f used a separate query-coverage threshold of ≥90%.

Using identical model weights, structures and observations, Fig. 2h compares the task-specific interaction score with the total-score difference on the intact wild-type structure. Supplementary Table 1 holds the interaction terms fixed and adds only folded-state site self-energy for folding or the site self-energy difference between complex and separated partners for binding. Each term is evaluated as wild type minus mutant.

For the fully exposed reference in Supplementary Fig. 1a, we retained the wild-type site geometry, treated all 960 probe directions as accessible and recalculated both SelfNet exposure features. Atom interactions and site couplings were held fixed. Figure 2g compares one run per training pool. Paired differences used 295 folding and 65 binding blocks for resampling. Filtering changed both training-set similarity and pool size.

#### Supplementary Method 3 Matching site environments and reconstructing atom contributions from residue scores

For each scorable position in 763 held-out structures, we masked its identity and side chain, calculated all 20 self-energies at step 150,000 and subtracted their site mean. We estimated relative solvent accessibility (RSA) independently from the observed protein heavy atoms by the Shrake–Rupley algorithm, using element-specific van der Waals radii, a 1.4 Å probe and 960 Fibonacci directions per atom. We normalized each residue’s accessible area by the theoretical maximum for its native identity. Target residues needed a complete set of standard heavy atoms and defined backbone $\varphi$ and $\psi$ angles[24,25].

The Ala390 and Ala436 examples in Fig. 3a were selected before inspecting the self-energies, on the basis of a shared native identity and backbone-angle bin and different burial status.

We matched buried (RSA $\leq 0.05$) and surface (RSA $\geq 0.25$) sites within chains in periodic 30° $\varphi$ and $\psi$ bins. Each bin received the smaller of its two site counts as its weight, and structures received equal weight. Shared 70%-identity sequence clusters linked the 756 eligible structures into 557 components, which we resampled 2,000 times for 95% percentile intervals. Candidate separation in Supplementary Fig. 2a was the mean absolute self-energy difference over all 190 candidate pairs. For Supplementary Fig. 2b, we calculated Spearman correlations over all 20 residue volumes reported by Harpaz et al.[26], using reduced cysteine. We computed Leu-minus-Ile differences within structures.

Supplementary Fig. 4a compares the contributions of Asn50 Oδ1 and Nδ2 with the sum over all eight Asn50 heavy atoms for each candidate at masked Arg41 in NovoTag657 (PDB 11MQ). Across 19 designed and 22 natural proteins, each target–partner pair required all standard partner heavy atoms and all 20 candidate scores. We held out one candidate at a time and reconstructed each atom’s contribution from its partner total by equal division, by fitting an atom-specific slope through the origin, or by fitting a slope and intercept. Fits used the other 19 candidates. For each structure, normalized error was the square root of the summed squared held-out residuals divided by the summed squared deviations from each atom’s mean across candidates.

#### Supplementary Method 4 Geometric selection of contacts, matched controls and training trajectories

The six examples in Fig. 3c were selected using native contact geometry, partner heavy-atom coverage and the location and sign of the model terms. The target–partner pairs below follow the main-figure order and use PDB author chain IDs and residue numbers. Candidate triplets list the native, group-removing and group-retaining identities.

35SB B:Arg63 NH1 ⋯ B:Gln21 OE1 (Arg / Leu / Lys)<br>
9WYU B:Glu127 OE1 ⋯ E:Lys113 NZ (Glu / Gln / Asp)<br>
36BS A:Arg70 NE ⋯ A:Gly95 O (Arg / Met / Lys)<br>
9N2Y A:Tyr92 CE1 ⋯ A:Ala27 Cβ (Tyr / Gly / Trp)<br>
9N30 A:Phe68 ring ⋯ A:Phe45 ring (Phe / Ala / Tyr)<br>
12WM A:Arg7 guanidinium ⋯ A:Tyr44 ring (Arg / Asn / Lys)

The cohort was assembled separately from the six examples in Fig. 3c. It comprised 22 soluble proteins, 96 yeast enzyme structures and 80 Arabidopsis enzyme structures, giving 198 structures in 196 sequence clusters, with one chain per structure. Directed intrachain pairs required complete backbones, at least four positions of sequence separation, a partner endpoint within 9.7 Å of the target virtual Cβ and only protein or water within 5.5 Å of the contact. For side-chain–side-chain and side-chain–backbone hydrogen bonds, donor–acceptor distances were 2.55–3.25 and 2.55–3.35 Å, minimum D–H⋯A angles were 115° and 105°, and minimum D⋯A–X angles were 100° and 95°, respectively (X is a bonded acceptor heavy atom). We used the closest carboxylate oxygen–cationic nitrogen pair at 2.42–3.30 Å for salt bridges and the nearest designated side-chain carbon pair at 3.25–4.02 Å for packing. T-shaped rings required a centroid distance of 3.30–5.60 Å, an acute interplanar angle ≥60°, lateral displacement ≤1.65 Å for at least one ring and a closest ring-atom distance of 3.1–4.2 Å. Cation–π contacts required a charge-to-centroid distance of 3.1–5.5 Å, height of 2.9–5.5 Å, lateral displacement ≤2.15 Å and closest heavy-atom distance of 2.85–4.5 Å. Both aromatic classes used the six ring carbons of the partner Phe or Tyr. Endpoints, candidates and controls for the expanded cohort were registered before scoring.

#### Supplementary Method 4 (continued)  Matched controls and independent geometry checks

On the fixed wild-type structure, we masked each target and calculated the group-removing minus group-retaining score at the registered partner atom or ring. Cross-site controls in Supplementary Fig. 3b matched native identity, candidate substitutions and atom chemistry on the same chain. Tolerances were 2 Å for endpoint distance, 1.5 Å for target virtual Cβ-to-partner distance and four for the count of neighbouring Cα atoms within 10 Å. We ranked controls by the sum of the three tolerance-normalized differences, retained up to three distinct target sites and subtracted their mean response from the contact response. Same-site controls in Supplementary Fig. 3c used chemically matched alternative partners outside the contact definition with the same distance tolerances. We calculated the fraction with smaller absolute responses than the actual contact, counting ties as one-half. We averaged within contacts, structures and sequence clusters in turn, weighted clusters equally and resampled clusters 5,000 times for 95% percentile intervals. The endpoint-distance tolerance was reduced to 1 Å for sensitivity analysis.

For Fig. 4, HBPLUS 3.2[27] independently checked hydrogen bonds. Reduce[28] added hydrogens without side-chain flips, and PROBE[29] verified van der Waals packing contacts. We recomputed RING 4.0[30] criteria for salt bridges and aromatic contacts and cross-checked against official outputs for all 198 structures. Retained contacts passed independent verification and had at least one evaluable same-chain cross-site control that failed the corresponding criterion. We held contacts, partner atoms and normalization sets fixed across all 16 checkpoints from initialization to step 150,000 at 10,000-step intervals. For the native candidate, magnitude was the absolute value of the signed sum over the specified atoms. Share was the sum of their absolute contributions divided by the corresponding sum over all scored partner heavy atoms. The six panels included 201, 521, 2,805, 9,223, 126 and 30 directed contacts, respectively. HBPLUS required donor–acceptor and hydrogen–acceptor distances ≤3.9 and ≤2.5 Å, respectively, and three angles ≥90°. PROBE used a 0.25 Å probe at 16 dots $Å^{-2}$ and excluded severe clashes. RING checks required charge centres within 4.0 Å for salt bridges, centroids within 6.5 Å and an acute interplanar angle >50° for T-shaped rings, and a charge-centre-to-centroid distance ≤5.0 Å and angle to the ring normal ≤45° for cation–π contacts. Supplementary Table 2 gives the charge-matching procedure.

#### Supplementary Method 5  Experimental measurements and atomwise scores for the mutation examples

The Mutation Studio example in Fig. 5a uses only PCNA chain A and p21 chain B in wild-type 7KQ1. We masked Ser146 identity and side chain, subtracted the Arg term from the Ser term for each scored PCNA heavy atom at step 150,000 and summed the 74 terms. The viewer ranks atoms by absolute difference and maps them by chain, residue number, insertion code and atom name, exposing both candidate scores for the His44 backbone carbonyl oxygen.

For CI2, we used chain A of wild-type 7A1H, which was sampled twice during self-supervised training. We took the individually fitted folding free energies at 298 K for wild type and seven single substitutions from Table 1 of Hamborg et al.[31] and calculated experimental changes as mutant minus wild type. D55G had the lowest measured folding free energy in this set. In Fig. 5b, we masked position 55 on the fixed structure and summed wild-type minus mutant model terms across 100 environmental heavy atoms.

For PCNA–p21, we matched peptide sequences in Supplementary Table S1 of Horsfall et al.[32] to the steady-state surface plasmon resonance dissociation constants in their Table S2. The length-matched set contained 19 single and seven double substitutions. We excluded the entry labelled M147I because its sequence also lacked Arg155. The experimental peptides were C-terminally amidated. The model used standard amino acid representations. T145R/S146R had the lowest measured dissociation constant in this set. In Fig. 5c, we masked both sites simultaneously and scored p21 copies B and D separately against the

PCNA trimer (A, C and E) in 7KQ1. For each target position, we aligned terms by partner residue identity, residue number and atom name, summed the available terms and divided by two to weight both copies equally. We ranked atoms by the signed sum across both sites and displayed the two site contributions from the joint-mask calculation for the ten highest-ranked atoms. Distances to the nearest wild-type target side-chain heavy atom came from chains A and B.

#### Supplementary Method 6 | TMol force-field energy-difference scoring

**TMol software and structural inputs.** We evaluated a supplementary force-field control on the folding and binding cohorts in Fig. 2c,d with TMol 1.0.0[33] (release v1.0.0, commit 17d2bc28066834bb970ab4fa1c74981e07d74445), using PyTorch 2.14.1, CUDA 13 and the unmodified default beta2016 scoring weights[34]. We defined the local-relaxation energy-difference protocol for this study. Inputs and mutation identities were taken from the frozen benchmark manifests. The folding manifest mapped 370,451 source prediction identifiers from 601 structural inputs to the 366,334 records in 664 common experimental backgrounds. The binding manifest retained 4,697 distinct predictions from 264 structural contexts, with the original multi-chain partner assignments; these predictions covered the 5,291 numerical observations before background eligibility filtering. We retained protein amino acids and their observed coordinates, converted selenomethionine to methionine, and omitted waters and non-amino-acid components. Residues lacking observed N, $C\alpha$ or C coordinates were omitted with an explicit source-to-prepared mapping, and chain breaks were retained instead of joining across missing residues. None of the required substitutions mapped to an omitted residue. Missing carbonyl O or side-chain atoms and hydrogen atoms were constructed by the official TMol importer; missing backbone anchor coordinates were not generated.

**Local sampling and coordinate constraints.** For each variant, we selected all prepared native residues with a heavy atom within 10 Å of any heavy atom of a substituted residue. Multiple substitutions used the union of these shells. The same native selection was mapped to wild-type, mutant, complex and separated-partner endpoints. All substitutions were imposed together in identity-restricted packing; other residues retained their native amino acid identities. We used the Dunbrack, FixedAAChi and IncludeCurrent samplers, followed by one repeat of the TMol four-stage MonomerRelax2019 FastRelax schedule[35,36]. Only side-chain Cartesian coordinates within the selected shell were movable. Backbone coordinates, atoms outside the shell and the partners’ rigid-body arrangement were fixed. The default repulsive-weight ramp was used during optimization, and the original scoring weights were restored before final energy evaluation. No Backrub sampling was performed. We used three independent trajectories. The three base seeds were 20261205, 20261206 and 20261207; each was offset by the integer represented by the first eight hexadecimal characters of the archived batch-key SHA-256 and reduced modulo $2^{31} - 1$. The batch key encoded the ordered source identifiers and any deterministic batch-split path. Batches contained at most 16 binding or 128 folding variants, with a padded-residue budget of 16,000; failed batches were split recursively in half. We archived batch membership, seeds, endpoint energies and minimizer diagnostics. Endpoints with no movable side-chain atoms retained their coordinates and still contributed their energies.

**Endpoint energies and mutation scores.** For folding, trajectory r yielded the energy change $\Delta\Delta E_{fold,r} = E_{Mut,r} - E_{WT,r}$, including the default amino acid reference terms; no explicit unfolded-state ensemble was introduced. For binding, C denoted the complex and A and B the complete chain groups of the two experimental partners. Each separated partner was extracted with its original coordinates from the wild-type complex and optimized independently under the same local constraints. We calculated $\Delta\Delta E_{bind,r} = (E_{C,Mut,r} - E_{A,Mut,r} - E_{B,Mut,r}) - (E_{C,WT,r} - E_{A,WT,r} - E_{B,WT,r})$. The reported score was $-(\Delta\Delta E_1 + \Delta\Delta E_2 + \Delta\Delta E_3)/3$ for either task. These uncalibrated TMol energy differences were used to rank experimental free-energy changes and were not converted to kcal $mol^{-1}$. Neither a predictor nor the energy weights, sampling parameters or aggregation rule was fitted to the evaluation labels. Correlations used the original within-background ranks, observation weights and frozen common-cohort membership defined in the main Methods.

**Construction checks and failed-member recovery.** We checked the imposed sequence identities, endpoint completeness, finite energies, energy-difference arithmetic, trajectory mean and fixed-backbone coordinates for every prediction. The backbone-coordinate tolerance was 10−4 Å. We recorded converged, stalled and iteration-limit states separately; completion denoted protocol execution. The original 4,676 successful binding predictions were preserved. Recovery was restricted to 21 entries identified by execution failure before calculating the complete-cohort correlation. For 20 substitutions of disulfide-bonded Cys, only disulfide bonds incident to the substituted Cys were removed in the mutant endpoints using explicit canonical connectivity; wild-type and unrelated disulfides were retained, and automatic re-detection of the removed bonds was disabled. One packing-induced backbone-coordinate drift was projected back onto the fixed reference before minimization, with the original 10−4 Å check retained and projection prohibited if the raw Cartesian component drift exceeded 10−3 Å. The original singleton batch keys and three trajectory seeds were restored for these entries. Failed records and original successful outputs remained archived. Formal comparisons retained the complete frozen cohort and its background eligibility rules.
